# Interpretable and reusable dynamics emerge through sequence learning

**DOI:** 10.64898/2026.12.18.775305

**Authors:** Mara-Ioana Ivan, Emmanouil Giannakakis, Carlos Wert-Carvajal, Claudia Clopath

## Abstract

Flexible behaviour relies on the ability to reuse familiar elements and combine them into new structured sequences. Neural recordings increasingly reveal representations of such compositional structure, but how these representations arise through learning and to what extent they can be flexibly reused remain unclear. Here, we ask whether such structure can emerge in a recurrent network as it learns to generate structured sequences. A recurrent network could in principle learn the sequences by memorising input–output mappings or exploiting task-specific shortcuts. Instead, we find that the network develops smooth count-dependent trajectories, phase-selective activity, ordinal-position modulation within repeated segments, and partial separation between abstract role structure and symbol identity. We then show that these learned dynamics are reusable across symbol content and time. Pretraining on a set of symbols facilitates learning a second, simultaneous sequence with new symbols, even with frozen recurrent connectivity, while similar recurrent dynamics reappear across successive cycles when the network is trained to generate the same sequence in a loop. Together, these results suggest that the task itself can give rise to structured, reusable neural dynamics without explicit supervision of the underlying internal computations.

## Introduction

A key feature of behaviour is the ability to consolidate and reuse previously learned action motifs and the rules that organise them [1]. When learning a new motor sequence [2], drawing an unfamiliar object [3–5], or understanding a new sentence [6, 7], humans and animals often reuse parts of what they already know, such as a movement, a word, a visual category, a rule, a sequence structure, or a previously learned relation. This ability suggests that behaviour is not simply stored as a collection of isolated solutions, but organised around reusable components that can be recombined when the task changes. Often described as compositional generalisation, this capacity to generate novel behaviour by recombining previously learned elements offers a route to more flexible learning [8, 9]. First, a novel problem can sometimes be solved from few examples if it can be expressed as a new arrangement of familiar parts [10]. Second, new behaviours can be acquired over time by reusing and recomposing existing structure, rather than by destructively relearning each task from scratch [11–14].

Compositionality is often framed as relying on two ingredients. The first is a set of symbols or primitives, reusable elements such as strokes, movement motifs, or action components [15]. The second is a set of rules or procedures that organise these elements, such as repeating, switching, counting, terminating, or binding a particular symbol to a role [16, 17]. A compositional system should therefore learn not only the elements of behaviour, but also the set of procedures that recombine them independently of their concrete identity [8, 9, 18]. Compositionality can be understood as a continuum, with systems differing in the extent to which their representations and computations can be independently recombined [19].

In neuroscience, growing evidence supports the idea that the compositional structure observed in behaviour is also reflected in neural activity. Human neuroimaging work shows that compound rules can be decoded from activity patterns in prefrontal and parietal cortex using classifiers trained only on the simpler rules from which they are composed [20]. In hippocampal–prefrontal circuits, replay sequences appeared to assemble elements into candidate configurations during problem solving [21]. From a geometrical perspective, representations of task variables in population state space were found to be preserved across different contexts [22], and neural subspaces reused across related tasks [13], potentially supporting generalisation.

A subset of these experimental studies has focused on the neural organisation during sequential behaviour. Neural activity has been shown to reflect progress within repeated syllables in songbirds [23] and towards goals in mice [24], while distinct striatal pathways contribute to the organisation of action subsequences [25]. Neural representations of sequence structure have been shown to generalise across different movements in humans [26] and across spatial and visual sequences in macaques [27–29]. Primate drawing experiments suggest that sequence elements and the rules that organise them are represented in distinct brain areas [4, 5].

While experiments can reveal signatures of compositionality in behaviour [3, 30] and more recently in neural activity [4, 5], it remains difficult to determine how such structured representations emerge in neural circuits and how the resulting dynamics support flexible behaviour. Computational models allow us to systematically manipulate the conditions under which these representations arise and generate predictions that can be tested experimentally. Several learning approaches have been shown to promote the emergence of compositional representations, including predictive learning [31], primitive pretraining [32], meta-learning [33], and multi-task learning [34]. In the context of sequential tasks, abstract representations were shown to emerge in recurrent networks trained to classify sequences [35]. Recent work identified a neural mechanism for rule-based action sequence generation, in which recurrent dynamics progress along shape-specific manifolds and transition between them while preserving information about upcoming repetitions [36].

Along these lines, here we ask whether, and to what extent, structured neural representations emerge naturally through sequence learning, and how they can be reused to support flexible behaviour. We train a recurrent neural network (RNN) on a sequence-generation task and examine its learned internal organisation. RNNs are naturally suited to sequential processing, but successful sequence generation does not necessarily imply a compositional solution, as the network could learn a different neural trajectory for each symbol combination. Instead, we find that the network develops internal structure that reflects the underlying sequencing rules, and show how such structure can be reused both to support additional symbol content and during cyclic sequence generation.

## Results

We set out to investigate whether a recurrent neural network trained to generate compositional action sequences develops interpretable internal representations aligned with the structure of the task. Our model consists of a vanilla recurrent neural network trained on a controlled action-sequence task of the form *A*^*n*^*B*^*m*^*C*^*k*^, meaning “repeat shape A *n* times, then repeat shape B *m* times, then repeat shape C *k* times, then stop” (Fig. 1a). This task captures key aspects of sequential behaviour, such as repetition and switching between subsequences, observed across experimental paradigms for structured drawing, motor sequences, and birdsong [5, 23, 25].

**Fig. 1.**
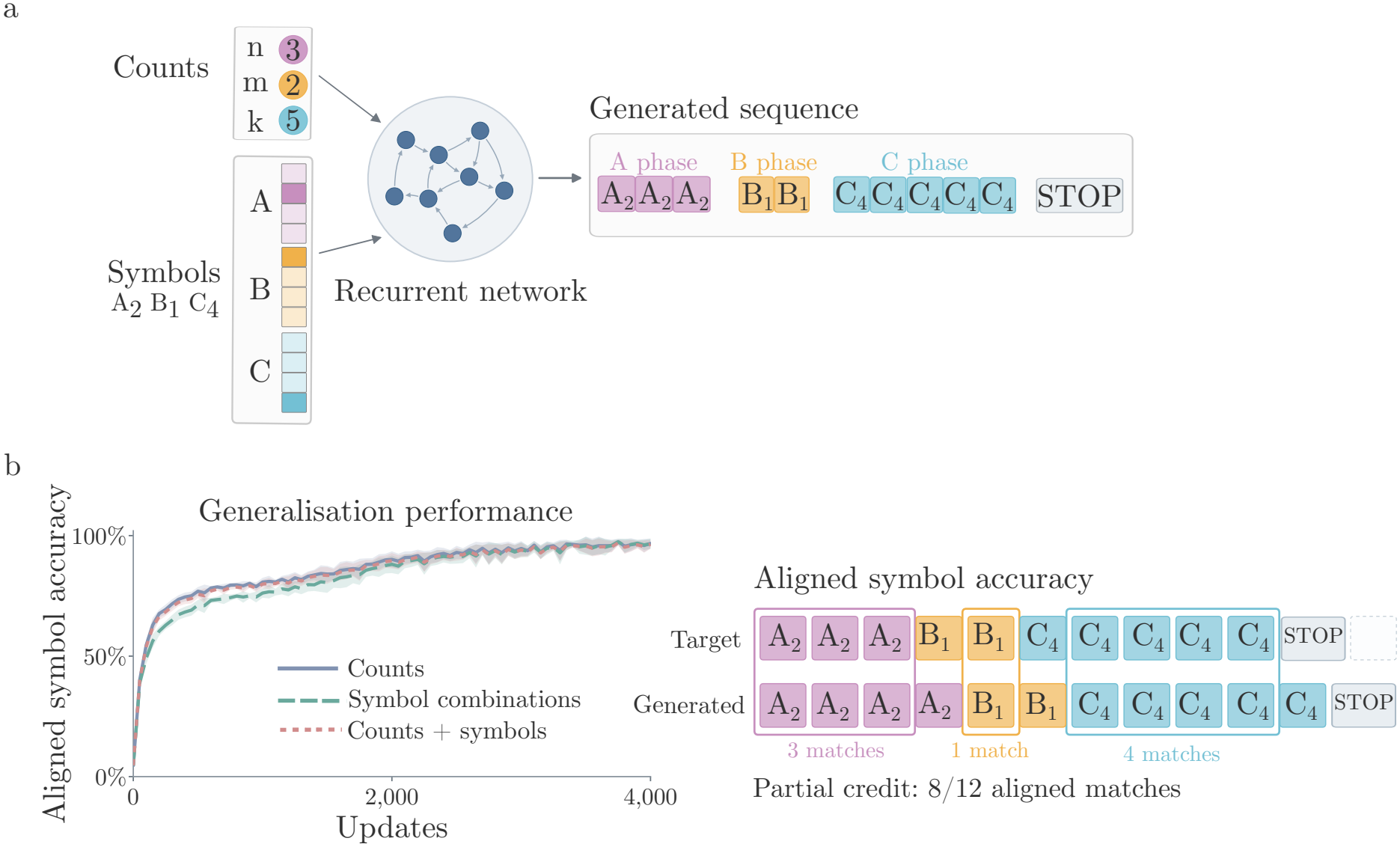
A recurrent network learns and generalises in a compositional action-sequence task. **a**. Schematic of the task and the recurrent neural network model. Each trial is defined by specific symbols (e.g. *A*_2_, *B*_1_, *C*_4_) and associated counts (e.g. 3, 2, 5), requiring the network to produce ordered repetitions followed by a STOP instruction. The network receives an input instruction specifying counts and symbols and must generate the full output sequence. **b**. Performance across different generalisation regimes, evaluated using aligned symbol accuracy, meaning we compare the target and the generated sequence position by position. We test generalisation to new counts (interpolation and marginal extrapolation), generalisation to novel combinations of known symbols, and joint generalisation to new counts and novel combinations. Curves show mean performance across 10 seeds, with shaded regions indicating *±*1 standard deviation.

Each trial specifies three repetition counts, *n, m*, and *k*, and three symbols, *A*_*a*_, *B*_*b*_, and *C*_*c*_, assigned to the abstract roles *A, B*, and *C*. The network is trained using supervised learning to match target sequences of the form 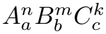 STOP, without receiving any direct supervision of its internal representations.

### A recurrent network learns and generalises in a compositional action-sequence task

We first examine whether the network learns to generate the instructed sequences and whether this ability extends to examples not encountered during training. During evaluation, the network generates sequences until it outputs STOP or reaches a maximum allowed length, without being explicitly told when to stop.

We test two forms of generalisation. The first is count generalisation, where the network must generate sequences with repetition counts that were not seen during training. Each of the three counts, *n, m*, and *k*, takes values from {1, 2, 3, 5, 7, 8, 9} during training. We then test counts 4 and 6, which lie between the trained values (interpolation), and count 10, which lies beyond the training range (extrapolation). A generalisation example is one where at least one of the counts is either an interpolation or extrapolation value, for example (*n, m, k*) = (4, 2, 5).

Second, we test the ability of the network to generate novel combinations of familiar symbols. Each individual symbol appears during training, but some combinations are not encountered. For example, the combination *A*_1_*B*_1_*C*_1_ is not encountered during training, although each individual symbol appears in other combinations. This tests whether the network can recombine familiar elements rather than simply memorise complete sequences.

The network successfully learns the task, and generalises to held-out count values and to novel combinations of familiar symbols (Fig. 1b). This indicates that training does not only produce memorisation of complete sequences, but rather that the network learns enough of the task structure to support generalisation beyond the training examples.

Altogether, these results show that the network learns to generate the instructed sequences and can generalise to new repetition counts and combinations of familiar symbols, providing a basis for investigating the internal representations that emerge during learning.

### Recurrent state geometry captures repetition counts and role–symbol structure

We next explore whether the network’s hidden activity reflects the underlying structure of the task, such as the instructed repetition counts, abstract sequence roles, or symbol identities. These analyses could reveal patterns to look for in experimental neural recordings. To this end, we collect the network’s activity during sequence generation and project it with principal component analysis (PCA) to discover the low-dimensional structure of the neural activity.

#### Count-dependent dynamics

We first examine whether repetition counts are represented in an ordered way in the network’s recurrent activity, such that consecutive counts produce nearby trajectories in state space. We vary all three counts together, keeping *n* = *m* = *k*, and compare the resulting trajectories. We find that trajectories for held-out counts fall between those of neighbouring trained counts (Fig. 2a). For example, the trajectory for count 4 lies between those for counts 3 and 5, while the extrapolation value 10 extends just beyond that of the largest trained count, 9. This suggests that the network does not represent counts only as isolated memorised cases, but develops smoothly organised recurrent activity across count values.

**Fig. 2.**
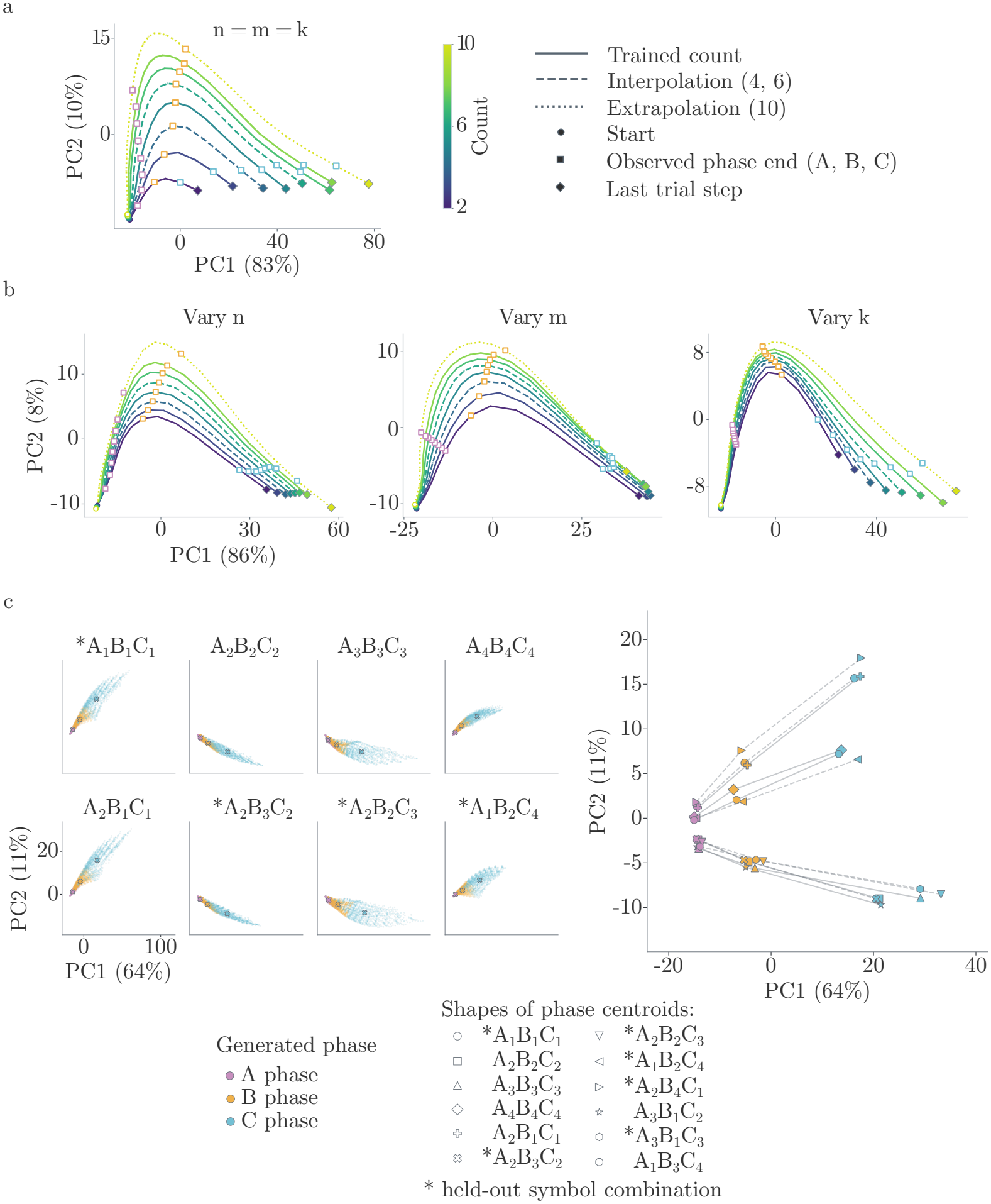
PCA reveals count-dependent and role–symbol organisation. A separate PCA is fitted for each panel (a– c), with all trajectories within a panel projected onto the same PCA space. **a, b**. Smooth count-dependent trajectories emerge in recurrent state space. Each trajectory represents the recurrent activity in PCA space during a single trial with a specific count combination (*n, m, k*) and fixed symbol identities *A*_1_, *B*_1_, *C*_2_, coloured by the instructed repetition count. **a**. When *n* = *m* = *k* are varied together, held-out interpolation counts lie between neighbouring trained-count trajectories in PCA space, and the extrapolation count just after the last training count. **b**. When one count is varied while the other two remain fixed at 5, the corresponding generated phase is selectively stretched in recurrent state space (legend and colourbar as in panel a). Open circles indicate the beginning of each generated trial, squares mark the last observed timestep of each *A, B*, or *C* phase, and diamonds indicate the final recorded timestep. **c**. Shared PCA across different symbol combinations reveals a common *A → B → C* progression in the leading principal component potentially representing the abstract role regardless of the concrete symbols, with symbol identity represented from PC2 onwards. (Left) Each subplot corresponds to a fixed symbol combination, with activity collected across trials with different count combinations (*n, m, k*). Each point represents the hidden state at a single timestep of a correctly generated trial, projected onto PC1 and PC2 and coloured according to the generated phase. (Right) Phase centroids of symbol combinations shown on the left, in the same PC1–PC2 space. Asterisks indicate held-out symbol combinations. Panels a and b use PCA bases fitted to their respective count-trajectory sets, while panel c uses a shared PCA across symbol combinations.

We then vary one count at a time while holding the other two fixed. We find that changes in each instructed count mainly affect the corresponding part of the trajectory, such that varying *n* stretches the *A* phase, varying *m* stretches the *B* phase, and varying *k* stretches the *C* phase (Fig. 2b). The effect is clearest in the more linear regions of the trajectories and less visually pronounced for *m* due to their curvature. Thus, count information is reflected in the recurrent dynamics in a phase-specific way, with the length of each phase primarily reflecting its own instructed count.

These count-dependent trends (Fig. 2) were consistent across seeds visually in PC space and when quantified in the full hidden-state space (Supplementary Fig. S1), and remained visible in principal components beyond PC1 (Supplementary Fig. S2a,b).

#### Role–symbol geometry

Beyond repetition counts, the task also requires the network to generate the same sequence structure using different symbols. We therefore ask whether recurrent activity distinguishes abstract sequence roles from the identities of the symbols assigned to them. Here, *A, B*, and *C* define the three roles or phases of the sequence, while *A*_1_, *A*_2_, *A*_3_, and *A*_4_ represent different symbols that can occupy the *A* role.

To study this, we compare recurrent activity across different symbol combinations using a shared PCA space. We find that the first principal component primarily captures the common *A*–*B*–*C* phase organisation across different symbol combinations (Fig. 2c), while trajectories separate according to the symbol assignment in the remaining PCs, an organisation that is also preserved for symbol combinations held out during training (Fig. 2c, Supplementary Fig. S2c). Thus, abstract role structure and concrete symbol identity are both represented and partially separated across PCA dimensions, with the largest source of variance reflecting the abstract role, and the remaining PCs differentiating between symbol identities.

### Recurrent connectivity reflects the sequential structure of the task

We next investigate whether the sequential structure of the task is reflected in the learned recurrent connectivity. We first group recurrent units according to their phase preference, such that each unit is assigned to the phase during which its mean z-scored activity is highest (Fig. 3a). We then group the recurrent weights according to the phase assignments of their sending and receiving units and compute the mean signed connectivity within and between groups (Fig. 3b). The resulting connectivity matrix reveals structured interactions between groups. Within-group connections are on average positive, while connections between groups are asymmetric, with positive mean connectivity from earlier to later phase groups (*A* to *B, A* to *C*, and *B* to *C*) and negative connectivity in the reverse direction (*B* to *A, C* to *B*, and *C* to *A*). The learned connectivity therefore reflects the sequential structure of the task, with connectivity patterns that may facilitate progression through the *A → B → C* sequence while suppressing previously active phases.

**Fig. 3.**
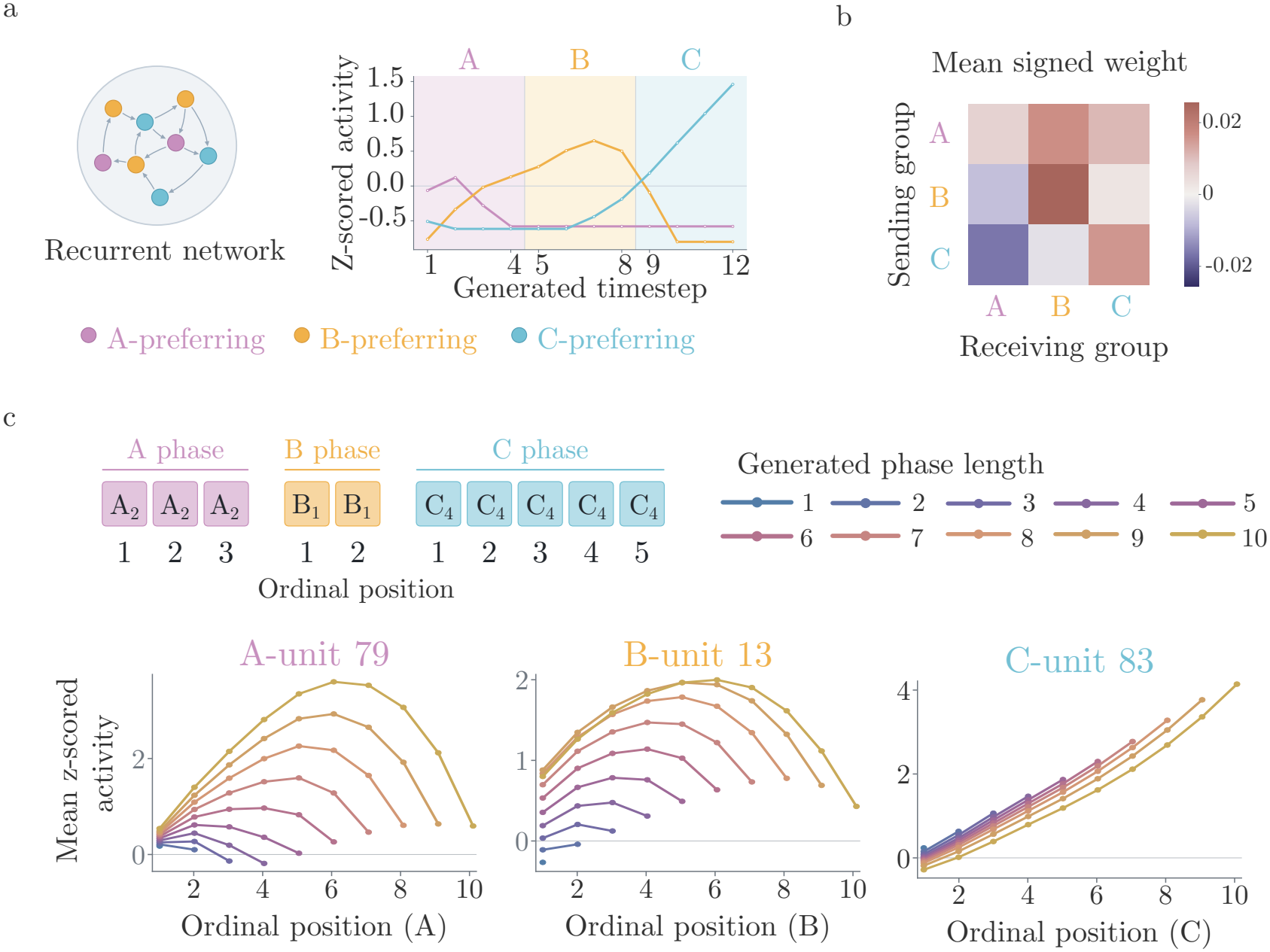
Recurrent connectivity and neuronal activity reflect progress through the sequence. **a**. (Left) Hidden units are grouped according to their preferential activity during the generated *A, B*, or *C* phase. Phase preference is defined from mean z-scored activity across multiple trials. (Right) Example traces show the most selective *A*-, *B*-, and *C*-preferring neurons during a representative generated sequence (*n* = *m* = *k* = 4 with *A*_2_, *B*_1_, *C*_4_). **b**. Recurrent connectivity reflects the sequential structure of the task. The figure shows the mean signed recurrent weights between phase-specific populations. Rows denote sending groups and columns denote receiving groups. Each entry represents the mean signed recurrent weight across all connections between the corresponding groups. Within-group connectivity is positive (main diagonal), while interactions between groups are asymmetric, with positive mean connectivity in the direction of sequence progression (above the main diagonal) and negative mean connectivity from later to earlier phase groups (below the main diagonal). This organisation is consistent with recurrent interactions that support progression through the *A → B → C* sequence. **c**. Individual neurons develop ordinal-position tuning within repeated segments. Neurons with the strongest phase preference for *A, B*, and *C* are plotted as a function of ordinal position within their preferred generated phase. Within a repeat, activity varies systematically across ordinal positions, suggesting that recurrent activity reflects progress through the current segment. Across repeat lengths, neural activity often differs from the beginning of the segment, suggesting that the network might represent the total repeat length to be generated. Curves show mean z-scored activity across eligible correct trials, separately for each generated phase length and ordinal position.

### Individual neurons track progress within sequence phases

Neural representations of progress through structured sequences have been observed across different forms of behaviour, including progress within repeated drawing actions in macaques [5], repeated syllables in songbirds [23], and towards goals in mice [24]. Here, we ask whether similar representations emerge in our model.

Using the phase preferences defined in the previous analysis, we select the neurons with the strongest preference for each phase and examine how their activity varies across repetitions within their preferred phase. A neuron that only encodes phase would distinguish *A, B*, and *C*, but would remain approximately constant or vary randomly across repetitions within the same phase. Instead, several of these neurons show systematic modulation by ordinal position, defined as the position of a symbol within its repeated segment (Fig. 3c). For example, *A*-preferring neurons become more active as the sequence progresses through the *A* phase, before decreasing their activity as the phase approaches its end. Similar activity profiles are observed in *B*-preferring neurons, while modulation in *C*-active neurons often appears as a pronounced ramp that may be amplified by the unbounded recurrent dynamics. Thus, neuronal activity reflects not only the current phase, but also progress within that phase.

Moreover, neuronal activity often differs across generated phase lengths from the beginning of the segment, with neurons showing higher initial activity for longer repeats. This suggests that the network might represent not only the current position within the repeat, but also the total number of repetitions to be generated. Together, these patterns are consistent with a for-loop-like computation in which the network tracks both how many repetitions are required and its progress through those repetitions [5].

We also examine the activity of the same neurons during their non-preferred phases. Ordinal-position modulation is generally strongest in each neuron’s preferred phase, although some neurons also show more general ordinal-position signals across non-preferred phases (Supplementary Figs. S3–S5).

Thus, individual neurons develop activity patterns that reflect both position within a repeated segment and the length of that segment, without explicit supervision of either variable.

### Learned recurrent dynamics are reused across symbol content

So far, we have shown that the task of generating structured sequences is itself sufficient to drive the emergence of interpretable neural dynamics, without explicitly imposing structure on the network’s internal representations. We next ask what the functional advantage of such representations is. If the network has learned a general sequencing structure, rather than a solution tied to particular symbols, this structure might facilitate learning a new sequence with the same underlying grammar.

To test this, we extend the original task to a dual-stream setting in which the network simultaneously generates ABC and DEF sequences, which we refer to as the ABC–DEF task. Both sequences follow the same instructed repetition counts (*n, m, k*), but use independently selected symbols. The two streams share the same recurrent dynamics and are generated through separate output heads. We compare networks pretrained on the original ABC task with randomly initialised networks, either allowing all parameters to remain plastic or freezing the recurrent connectivity during learning of the ABC–DEF task.

We find that ABC pretraining facilitates learning the ABC–DEF task, with the pretrained network reaching high accuracy substantially faster than the network trained from scratch (Fig. 4). Importantly, this advantage is also observed when recurrent connectivity is frozen, with the pretrained model reaching high accuracy at a similar rate regardless of whether its recurrent weights are frozen or plastic. This suggests that the previously learned dynamics can support the simultaneous generation of multiple symbol sequences without requiring further modification of the recurrent core.

**Fig. 4.**
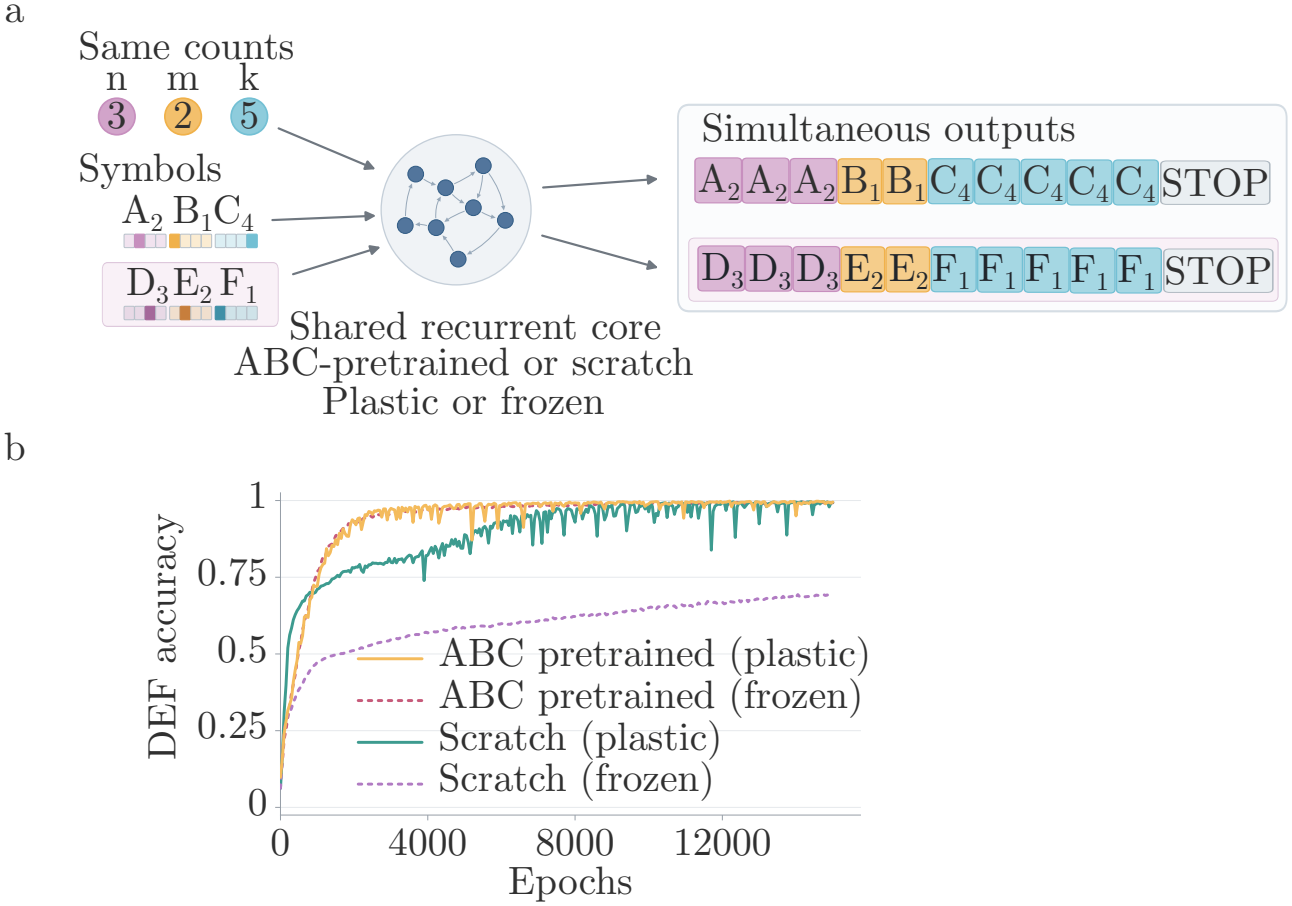
Learned recurrent dynamics support transfer to new symbol content. **a**. Schematic of the ABC–DEF transfer task. The network simultaneously generates ABC and DEF sequences using the same instructed repetition counts (*n, m, k*) but independently selected symbols. Both output streams share a recurrent core and have separate linear readout heads. **b**. Generalisation accuracy of the DEF output stream over 15,000 transfer training updates for networks pretrained on the original ABC task and networks trained from scratch, with recurrent connectivity either plastic or frozen. ABC pretraining facilitates learning of the new DEF sequence in the two-stream task, including when recurrent connectivity remains frozen.

These results suggest that the learned recurrent dynamics form a reusable sequencing scaffold, allowing a network initially trained on a single sequence to support additional symbol content simultaneously. This could provide a basis for learning more complex behaviours by reusing previously acquired structure, potentially including the simultaneous generation of sequences across different modalities.

### Recurrent dynamics are reused across successive cycles

We have shown that learned recurrent dynamics provide a reusable scaffold for generating new symbol content. We next ask whether these structured dynamics can also be reused across time, allowing the network to generate successive cycles of the same sequence by repeatedly traversing similar neural trajectories.

To investigate this, we train a separate RNN to continuously generate repetitions of the same 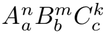 sequence in a loop (Fig. 5a). During training, sequences contain three or four complete ABC cycles. We then test whether the learned dynamics extend beyond the training horizon by examining sequences containing five and six cycles.

**Fig. 5.**
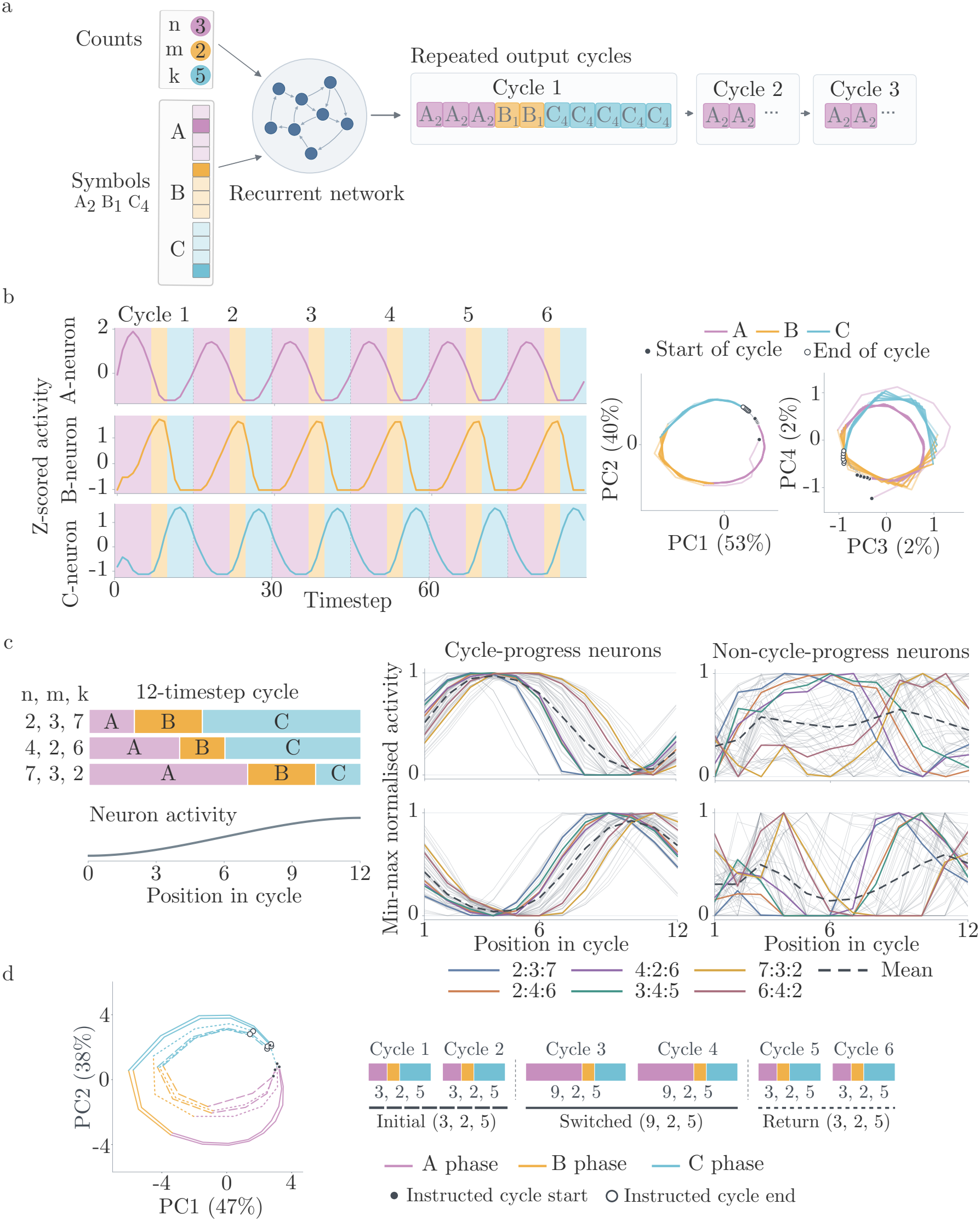
Recurrent dynamics are reused across successive cycles. **a**. Schematic of the continuous sequence-generation task, in which the network generates repeated 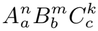 sequences. **b**. Recurring neural dynamics during continuous sequence generation. Individual *A*-, *B*-, and *C*-preferring neurons exhibit similar activity profiles across successive cycles (left), while PCA reveals recurrent trajectories that revisit similar regions of neural state space (right), following an initial transient. These patterns persist beyond the training horizon (cycles 5 and 6). The example shown uses (*n, m, k*) = (7, 3, 5) and symbols *A*_1_, *B*_1_, *C*_2_. PC1–PC2 and PC3–PC4 are obtained from a single PCA fit across all six cycles of this condition. Filled and open circles indicate the beginning and end of each cycle, respectively. **c**. Activity of individual neurons across sequences with different repetition counts (*n, m, k*) but the same total cycle length *n* + *m* + *k*. Cycle-progress neurons are identified based on the similarity of their temporal activity profiles across different phase allocations (see Methods). The analysis includes all 55 count allocations with *n* + *m* + *k* = 12, keeping symbols fixed at *A*_1_, *B*_1_, *C*_2_. Grey curves show individual allocations, coloured curves highlight selected examples shown in the legend as *n* : *m* : *k*, and the dashed curve indicates the mean across all allocations. **d**. Recurrent trajectories under changing cycle lengths during testing. We vary *n* from 3 to 9 and back to 3, while keeping *m* = 2 and *k* = 5 fixed, with two cycles per condition.

Although the task requires repeating the same output sequence, the network could in principle use entirely different neural dynamics for successive cycles, or follow similar trajectories in different regions of neural state space. Instead, we find that the network follows recurring neural dynamics across successive cycles (Fig. 5b). After an initial transient during the first cycle, neural trajectories repeatedly return to similar regions of neural state space, suggesting that the network learns to return towards similar beginning-of-cycle states even though the network was never given explicit feedback from previous outputs, resets of the recurrent state, or signals marking cycle boundaries. These patterns remain visible in the fifth and sixth cycles, beyond the training horizon.

To further understand how the network tracks progress through these repeated cycles, we ask whether individual neurons encode position within the entire ABC sequence, independently of its phase boundaries. To investigate this, we vary (*n, m, k*) while keeping the total cycle length *n* + *m* + *k* fixed. We identify neurons with general cycle-progress-like activity (Fig. 5c), whose temporal profiles remain relatively similar regardless of the relative proportions of the *A, B*, and *C* phases. Such neurons could keep track of how far the network has progressed through the current cycle, potentially supporting the return to similar neural states at the start of each repetition.

We next ask whether the learned cyclic dynamics can adapt to changes in cycle length, despite training only on repetitions of identical cycles. When varying *n* during testing, the recurrent trajectories expand or contract accordingly, returning to a similar region of state space after each *n* + *m* + *k* timesteps (Fig. 5d). This return at the start of each cycle occurs even when phase transitions are imperfect, for example when the *C* phase extends into the next instructed cycle.

Overall, the network develops recurrent dynamics that capture the cyclic structure of the task, with individual neurons tracking progress through each cycle, while retaining the flexibility to accommodate different repetition counts.

## Discussion

Simple compositional behaviour requires neural systems to organise simpler elements into structured sequences. In the action domain, this means producing the right element, repeating it the appropriate number of times, switching to the next element, and terminating at the correct moment. Although behavioural and neural evidence suggests that such structure is present in humans and animals, it remains unclear how the corresponding internal variables arise in neural circuits. Here, we asked whether these variables can emerge from the process of training on a compositional sequence-generation task itself. We find that, rather than simply learning input–output mappings or exploiting task-specific shortcuts, the network develops interpretable recurrent structure aligned with the latent structure of the task, and show that these learned dynamics can be reused across new symbol content and successive repetitions.

Although training provides no auxiliary supervision for internal counter-like variables, phase labels, ordinal-position labels, or role–symbol variables, these quantities emerge in the network’s hidden dynamics. Count-dependent trajectories are smoothly organised in recurrent state space, with trajectories for untrained interpolation counts falling between those for neighbouring trained counts. These findings complement recent computational work on rule-based action sequence generation [36], where larger repetition counts correspond to starting further from the edge of shape-specific manifolds. Phase-selective populations emerge during sequence generation, with individual neurons showing ordinal-position modulation, suggesting that the network tracks progress within repeated segments. Similar ordinal-position signals have been observed in several experimental studies [5, 23] and computational work [36]. Asymmetric recurrent connectivity between phase-selective populations may facilitate progression through the sequence while suppressing previously active phases. Together, these findings illustrate how the computations required by a task can be reflected in the organisation of both neural activity and recurrent connectivity [37]. Beyond repetition and switching, recurrent geometry reveals a common phase organisation across different symbol combinations, with abstract sequence roles partially separated from symbol identity, consistent with experimental findings in macaque structured drawing [4, 5].

We then asked whether these learned dynamics provide a functional advantage. Pretraining on *A*^*n*^*B*^*m*^*C*^*k*^ substantially accelerates learning of a second, simultaneous sequence with new symbols, even when recurrent connectivity is frozen. This suggests that the network develops a reusable sequencing scaffold, rather than a solution restricted to particular symbols. Such reuse could parallel the reuse of neural subspaces across compositionally related tasks observed in primate studies [13], and could facilitate learning more complex behaviours or content across multiple modalities by building on previously acquired structure.

We further investigated reuse across time. When trained to continuously repeat *A*^*n*^*B*^*m*^*C*^*k*^ sequences, the network developed recurring neural trajectories that persisted beyond the training horizon and adapted to changes in cycle length. We identified neurons with cycle-progress-like activity, whose temporal profiles remained relatively similar across different phase allocations. Such neurons could help track progress through an entire cycle, potentially supporting the return to similar neural states at the beginning of each repetition. Similar progress-related representations have been observed in the medial frontal cortex of mice, where neurons track progress towards a goal across different behavioural sequences [24].

Our findings suggest several directions for future experimental and computational work. The functional role of asymmetric recurrent connectivity could be tested by selectively disrupting the inhibitory pathways between phase-selective populations and examining whether phase transitions are delayed or impaired. Moreover, while our model shows a partial separation between abstract role and symbol identity in recurrent state space, primate studies suggest a stronger separation at the level of brain areas [4, 5]. Future work could investigate whether such separation can emerge at the level of distinct subnetworks.

Our model is deliberately simple and abstract, using discrete symbolic inputs and outputs to isolate basic computations of sequential composition. Providing the instruction at every timestep allowed us to focus on sequence generation rather than on memory for the instruction itself. Future work could incorporate more naturalistic inputs and outputs, as well as working-memory demands. Moreover, although the network generalises to new repetition counts and symbol combinations, extrapolation remains limited, particularly when the total sequence length exceeds the training range.

Another direction for future work is to investigate more complex forms of composition. Although our ABC–DEF experiment introduces simultaneous sequence generation, both streams follow the same repetition counts and underlying grammar. Future work could explore parallel or hierarchical composition involving independent or interacting rules, and investigate whether the same symbols can be assigned to different abstract roles based on contextual cues, allowing role–symbol binding itself to emerge through learning.

Overall, our findings suggest that the task itself can shape recurrent dynamics towards an internal solution resembling the algorithm needed to generate the sequence, without explicit supervision of the underlying computations. The ability to reuse these dynamics across symbol content and time suggests that such emergent structure may provide a foundation for more complex forms of compositional behaviour. Richer forms of compositionality may build on this reusable scaffold through additional learning pressures, such as greater task diversity, working-memory demands, or more complex compositional rules. More broadly, our findings provide insight into the neural basis of compositionality, highlight the importance of evaluating internal structure in neuroscience and artificial intelligence [38], and may inform the development of more interpretable and generalisable neurotechnology for structured behaviours such as handwriting and speech [39].

## Methods

### Task and network model

We construct a synthetic sequence-generation task that abstracts the visual–motor details of the primate action-grammar paradigm described by Tian et al. [5]. Each trial is defined by a condition (*n, m, k, a, b, c*), where *n, m*, and *k* specify repetition counts, and *A*_*a*_, *B*_*b*_, and *C*_*c*_ specify the concrete symbols assigned to the abstract roles *A, B*, and *C*. The target output is the corresponding ordered sequence

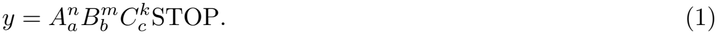

In this notation, *A*_*a*_ denotes the actual symbol assigned to abstract role *A*, which is repeated *n* times; *B*_*b*_ and *C*_*c*_ are defined analogously. Thus, the network has to generate *n* copies of the selected *A* symbol, followed by *m* copies of the selected *B* symbol, followed by *k* copies of the selected *C* symbol, and finally a STOP instruction.

At every timestep, the network receives the same instruction vector specifying the repetition counts and the symbol assigned to each role. For each abstract role, one of four possible symbols is selected. The input instruction contains three normalised count inputs and three four-dimensional one-hot encodings indicating the selected *A, B*, and *C* symbols, giving a total input dimension of 15. Count values are normalised by *n*_max_ = *m*_max_ = *k*_max_ = 10.

At each timestep, the network outputs logits over a vocabulary of 13 possible outputs, consisting of four *A* symbols, four *B* symbols, four *C* symbols, and STOP. The symbol with the largest logit is selected as the output. The previous output is not fed back into the network. The model therefore cannot generate the sequence by conditioning directly on its last generated symbol; instead, sequence progress, phase identity, and stopping must be maintained in the recurrent hidden state.

The model is a vanilla recurrent neural network with a ReLU nonlinearity and 100 hidden units,

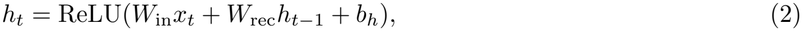

where *x*_*t*_ is the external instruction input at timestep *t, h*_*t*_ is the recurrent hidden state, *W*_in_ is the input-to-hidden weight matrix, *W*_rec_ is the recurrent weight matrix, and *b*_*h*_ is the recurrent bias. The input vector *x*_*t*_, containing the instructed repetition counts and symbol identities, remains constant at each timestep throughout a trial. A linear readout maps the hidden state to logits over the 13 possible outputs,

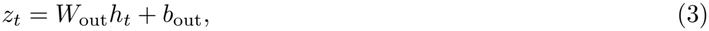

where *z*_*t*_ denotes the output logits, and *W*_out_ and *b*_out_ are the readout parameters.

### Training and evaluation

The network is trained with supervised sequence-level training. During training, each condition is run for the true target length

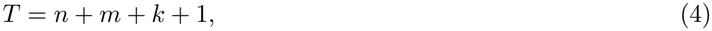

where the final timestep corresponds to the STOP signal. Training uses the fixed target length, whereas during performance evaluation and subsequent neural analysis, the network generates sequences autonomously. The instruction vector is provided at every timestep, and the network continues generating symbols until it emits STOP or reaches a maximum length of *n* + *m* + *k* + 5. This is essential for testing whether the network learns when to stop without being given the target length.

At each timestep, the network produces logits over the 13 possible outputs, and a cross-entropy loss is computed at each timestep against the target sequence,

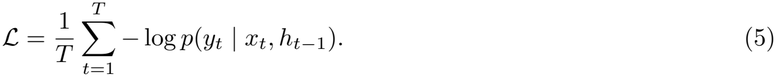

Sequences of different target lengths are padded within minibatches; padding positions are ignored in the loss and the padding index is not part of the output vocabulary. We trained the network for 4000 optimisation steps using the AdamW optimiser with a learning rate of 10^*−*3^, momentum parameters *β*_1_ = 0.9 and *β*_2_ = 0.999, *ϵ* = 10^*−*8^, a weight decay of 10^*−*4^, and a batch size of 64. All weights and biases were initialised from a uniform distribution 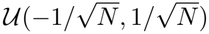, where *N* = 100 is the number of recurrent neurons. We implemented and trained the model using the PyTorch library.

We evaluate two forms of generalisation. First, we test count generalisation: whether the network can apply the learned sequence-generation procedure to repetition counts not seen during training. Counts range from 1 to 10 for each of *n, m*, and *k*. Training uses count values {1, 2, 3, 5, 7, 8, 9}, while {4, 6} are held out for interpolation and 10 is used for extrapolation. Second, we test compositional generalisation over symbols: whether the network can generate novel combinations of familiar symbols. There are 4 *×*4 *×*4 = 64 possible *A/B/C* symbol triples. A balanced set of 16 triples is held out, while the remaining 48 are used for training. We evaluate these two forms of generalisation separately, as well as in combination. The combined splits test novel combinations of symbols at held-out count values.

Performance is measured using aligned symbol accuracy rather than exact sequence match. This metric compares the generated and target sequences position by position, giving partial credit for each correctly generated symbol rather than requiring the entire sequence to be correct.

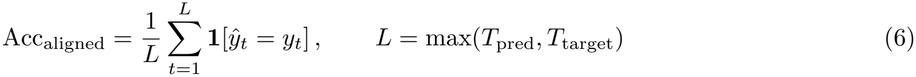

where *T*_pred_ and *T*_target_ denote the predicted and target sequence lengths, respectively, and **1**[*·*] is the indicator function; positions beyond the end of the shorter sequence are counted as incorrect.

We trained the RNN across 10 independent random seeds, using the same training procedure and hyperparameters but different random initialisations. Performance results are reported as the mean across seeds, with variability shown as *±*1 standard deviation unless otherwise stated. We compute the generalisation curves (Fig. 1b) that span multiple count conditions as equal-weight averages of the interpolation and extrapolation splits, calculated within each seed before averaging across seeds.

### Analysis of recurrent dynamics

#### Count-dependent dynamics

To visualise count-dependent dynamics, we apply principal component analysis to hidden-state trajectories from complete generated trials. Analyses include trajectories regardless of whether the predicted sequence exactly matches the target. Phase boundaries are defined as the last timestep of each successive *A, B*, and *C* segment in the sequence generated by the network. At each timestep, we treated the RNN hidden state as an *N*-dimensional population vector (*N* = 100). We concatenated hidden states from all analysed trajectories across time, and fitted PCA with timesteps as observations and neurons as features; we then projected each trajectory into this shared state space and plotted in temporal order. For each seed, we first vary the three counts jointly, with *n* = *m* = *k*, to test whether held-out interpolation counts fall between neighbouring trained counts in recurrent state space (Figs. 2a, S2a). For these visualisations, we use one representative trained network (seed 0) and hold the symbol identities fixed at *A*_1_, *B*_1_, and *C*_2_, allowing us to isolate changes in the recurrent dynamics associated with the instructed repetition counts.

We then compute a count-ordering metric in the full hidden-state space to check whether this pattern is consistent across seeds (Supplementary Fig. S1a). For each seed, we compare the distance between hidden-state trajectories with the difference between their count values using Spearman correlation. A high positive correlation indicates that nearby counts produce nearby trajectories, whereas more different counts produce more separated trajectories, consistent with a smooth count-dependent organisation of recurrent activity.

We next vary one count at a time while holding the other two fixed, to test whether changing each count selectively stretches the corresponding part of the trajectory, and visualise this using PCA (Figs. 2b, S2b). Symbols are held fixed in both analyses so that trajectory differences reflect instructed count rather than symbol identity. To test whether this phase-specific pattern is consistent across seeds, we compute a phase-specific count-sensitivity metric in the full hidden-state space (Supplementary Fig. S1b). For each seed, we measure how much hidden-state trajectories change across count values during the *A, B*, and *C* phases separately. High sensitivity in the *A* phase when varying *n*, in the *B* phase when varying *m*, or in the *C* phase when varying *k* indicates that count-related changes are concentrated in the matching part of the generated sequence.

We compute statistics across independently trained seeds. For the count-ordering metric, we test whether the Spearman correlations are consistently greater than zero. For the phase-specific sensitivity metric, we test whether sensitivity in the matching phase is greater than the average sensitivity in the two non-matching phases. We use one-sided permutation tests across seeds.

#### Role–symbol geometry

To analyse how recurrent state space represents abstract role (*A, B*, or *C*) and symbol identity (e.g. *A*_1_, *A*_2_, *A*_3_, or *A*_4_), we collect hidden states across multiple count conditions and symbol combinations. We include both diagonal symbol combinations, such as *A*_1_*/B*_1_*/C*_1_, and mixed combinations, such as *A*_1_*/B*_2_*/C*_3_. For each symbol combination, we include all count triples in the analysed range, so that the resulting phase clouds reflect recurrent activity across a broad range of sequence lengths. We label timesteps by abstract phase, and exclude the STOP timesteps. We fit a shared PCA across all analysed symbol combinations, allowing phase structure and symbol-dependent structure to be compared in the same recurrent state space (Figs. 2c, S2c).

#### Phase preference and recurrent connectivity

To identify phase-preferring neurons, we label each timestep according to the generated phase (*A, B, C*) and exclude STOP timesteps from this analysis. Neuron activity is z-scored across analysed *A, B*, and *C* timesteps,

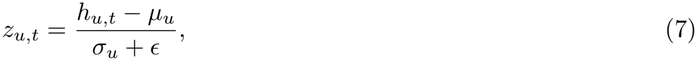

where *h*_*u,t*_ is the activity of neuron *u* at timestep *t, µ*_*u*_ and *σ*_*u*_ are the mean and standard deviation of that neuron’s activity across analysed timesteps, and *ϵ* = 10^*−*8^ is a small constant added for numerical stability. For each phase *r* ∈ {*A, B, C*}, we compute the mean z-scored activity 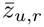, and each neuron is assigned to the phase for which 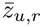 is largest, giving activity-defined *A*-, *B*-, and *C*-preferring populations. We select the most phase-selective neuron from each population, defined as the neuron whose mean z-scored activity in its preferred phase most exceeds its mean activity in either of the other two phases. To analyse whether these populations are reflected in the learned recurrent connectivity, we reorder the recurrent weight matrix according to the phase-preferring groups and compute mean signed weights within and between groups.

#### Ordinal-position tuning

To test whether phase-active neurons also encode progress within a repeated segment, we label each timestep within a generated *A, B*, or *C* segment by its ordinal position in that segment. We visualise the activity of top phase-active neurons as a function of phase length and ordinal position within the neuron’s preferred phase. The same neurons are also analysed during non-preferred phases to test whether ordinal-position modulation is phase-specific or instead reflects a more general sequence-progress signal. For each neuron, we plot the mean z-scored activity across eligible correct trials, grouped by generated phase length (Figs. 3c, S3–S5). For example, the curve for A phases of length 3 shows activity averaged across all correct trials containing an A phase of length 3, with the means calculated separately at ordinal positions 1, 2, and 3.

### The ABC–DEF task for transfer to new symbol content

To investigate whether learned recurrent dynamics can support new symbol content, we extend the original ABC task to a dual-stream setting, in which the network simultaneously generates two sequences, 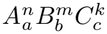 STOP and 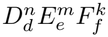 STOP, which share the same repetition counts (*n, m, k*) but use independently selected symbols.

The model retains a shared recurrent layer with 100 ReLU units, while the input instruction is expanded from 15 dimensions in the ABC task to 27 dimensions in the ABC–DEF task to include three normalised repetition counts and six four-dimensional one-hot symbol encodings. At each timestep, the shared recurrent state is projected through two separate linear output heads,

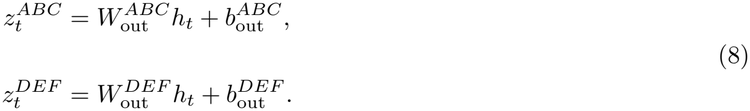

Each head produces logits over 13 possible outputs, corresponding to 12 symbols (4 for each abstract role) and a STOP signal. The predicted symbol in each stream is selected independently using the largest output logit.

We train both streams simultaneously using separate cross-entropy losses,

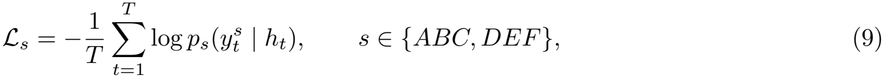

where 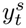 is the target symbol for stream *s* at timestep *t, p*_*s*_ is the probability distribution obtained by applying softmax to the corresponding output logits, and *T* = *n* + *m* + *k* + 1 includes the final STOP signal. The total training loss is the average of the two stream-specific losses,

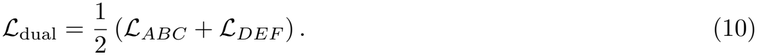

To test whether previously learned dynamics facilitate learning, we compare networks pretrained on the original ABC task with randomly initialised networks. In pretrained models, the recurrent parameters, original input weights, and ABC output head are initialised from the trained ABC network, while the additional DEF input weights and output head are randomly initialised using the same uniform distribution as in the original model.

For both pretrained and randomly initialised models, we compare fully trainable networks with networks in which the recurrent connectivity and biases are frozen, while the input weights and both output heads remain trainable. This gives four experimental conditions. Within each initialisation condition, the frozen and fully trainable models start from identical parameters. All four models receive the same minibatches throughout training. All models are trained for 15,000 optimisation steps using AdamW with a learning rate of 3 *×*10^*−*4^, weight decay 10^*−*4^, and batch size 64, with the remaining optimiser parameters identical to those of the original ABC task. Performance is evaluated every 250 optimisation steps on 96 conditions per split.

We use the same train-test split for the counts and symbol combinations as in the original ABC task, with independently sampled symbol assignments for the two streams in the new task. Each stream generates symbols until its own STOP signal is produced or a maximum length of *n* + *m* + *k* + 5 is reached. We evaluate the network using the aligned symbol accuracy, independently on each head (ABC and DEF).

### Continuous sequence generation and cyclic dynamics

To investigate whether learned recurrent dynamics can be reused across successive repetitions, we train a separate RNN to continuously generate the same 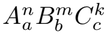 sequence in a loop. The model retains the original architecture with 100 ReLU units and a 15-dimensional instruction vector, but the output vocabulary contains only the 12 concrete symbols, without a STOP output.

For each condition (*n, m, k, a, b, c*), the target sequence consists of repeated cycles of 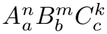. During training, each example contains either three or four complete cycles. As before, the network is trained using a cross-entropy loss computed at each timestep over the complete target sequence which now consists of multiple cycles, and the input instruction remains constant throughout each trial. We train the network from scratch for 15,000 optimisation steps using AdamW with a learning rate of 10^*−*3^, weight decay 10^*−*4^, and batch size 64, with the same initialisation scheme and remaining optimiser parameters as in the original ABC task.

The recurrent state is not reset between cycles. We evaluate the network over three to six complete cycles, extending beyond the training horizon.

To investigate the recurrent dynamics, we collect hidden states across six successive cycles and apply PCA. PCA is fitted jointly to the hidden states from all six cycles of the selected condition (*n, m, k*) = (7, 3, 5), with symbols fixed at *A*_1_, *B*_1_, *C*_2_ (Fig. 5b). The same PCA basis is used to visualise the trajectories in PC1–PC2 and PC3–PC4. We also examine the activity of individual *A*-, *B*-, and *C*-preferring neurons, z-scored across all six consecutive cycles for visualisation. Phase preference was determined from the first-cycle hidden states.

To identify neurons with general cycle-progress-like activity (Fig. 5c), we systematically vary (*n, m, k*) while keeping the total cycle length *n* + *m* + *k* = 12 fixed, considering all 55 possible positive count allocations with each count no greater than 10. Symbol identities are held fixed at *A*_1_, *B*_1_, *C*_2_. For each condition, we generate six cycles and average neuronal activity separately over cycles 2–4 and 5–6. We normalise each activity profile to range from 0 to 1 and quantify its similarity to the average profile across all other count allocations using the coefficient of determination *R*^2^. We select neurons with the most consistent activity profiles across allocations in both cycle windows, excluding neurons with an activity range below 0.1.

To test whether the learned cyclic dynamics can adapt to changes in cycle length (Fig. 5d), we vary *n* from 3 to 9 and back to 3 during testing, with two cycles per condition, keeping *m* = 2, *k* = 5 and symbol identities fixed. The input instruction is updated at the corresponding cycle boundaries, without resetting the hidden state or changing the network parameters. PCA is fitted to the hidden states across all six cycles of this trial.

## Declarations

### Code availability

The code used for model training and analysis is available at https://github.com/MaraIvan20/rnn_compositional_repo.

## Acknowledgements

We thank Lucas Tian, Gauthier Boeshertz, Masahiro Nakano, and Isabel Cornacchia for helpful discussions and feedback.

## Supplementary information

**Fig. S1.**
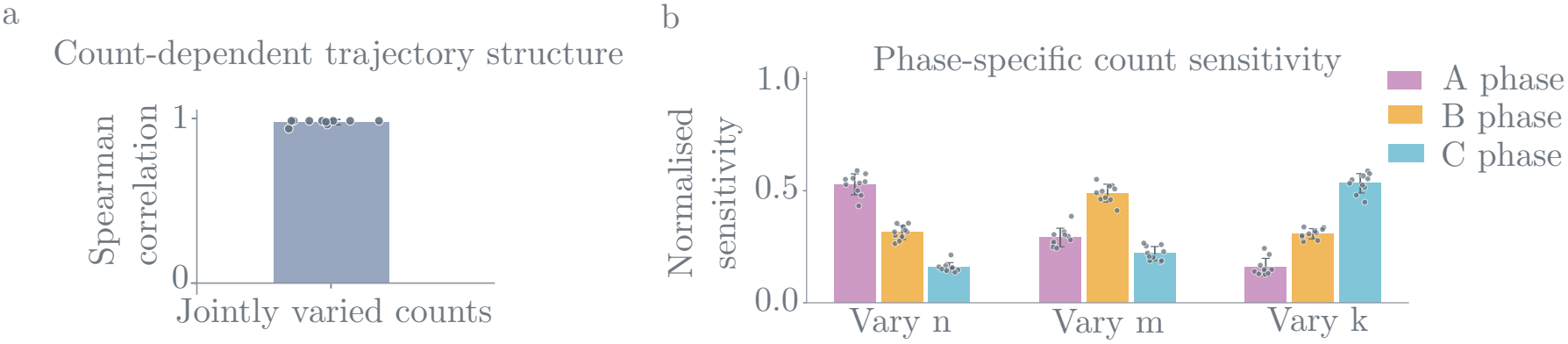
Across-seed quantification of count-dependent recurrent dynamics. **a**. Across seeds, pairwise hidden-state trajectory distances were positively correlated with pairwise count differences, indicating that nearby counts produced nearby trajectories and more different counts produced more separated trajectories. Statistics: one-sided permutation test across seeds, *p* = 0.002. **b**. Across seeds, count sensitivity was strongest in the matching output phase: varying *n* most strongly affected the *A* phase, varying *m* the *B* phase, and varying *k* the *C* phase. Statistics: one-sided permutation tests across seeds, *p* = 0.004 for each comparison. Points indicate individual seeds; bars show mean *±* SD.

**Fig. S2.**
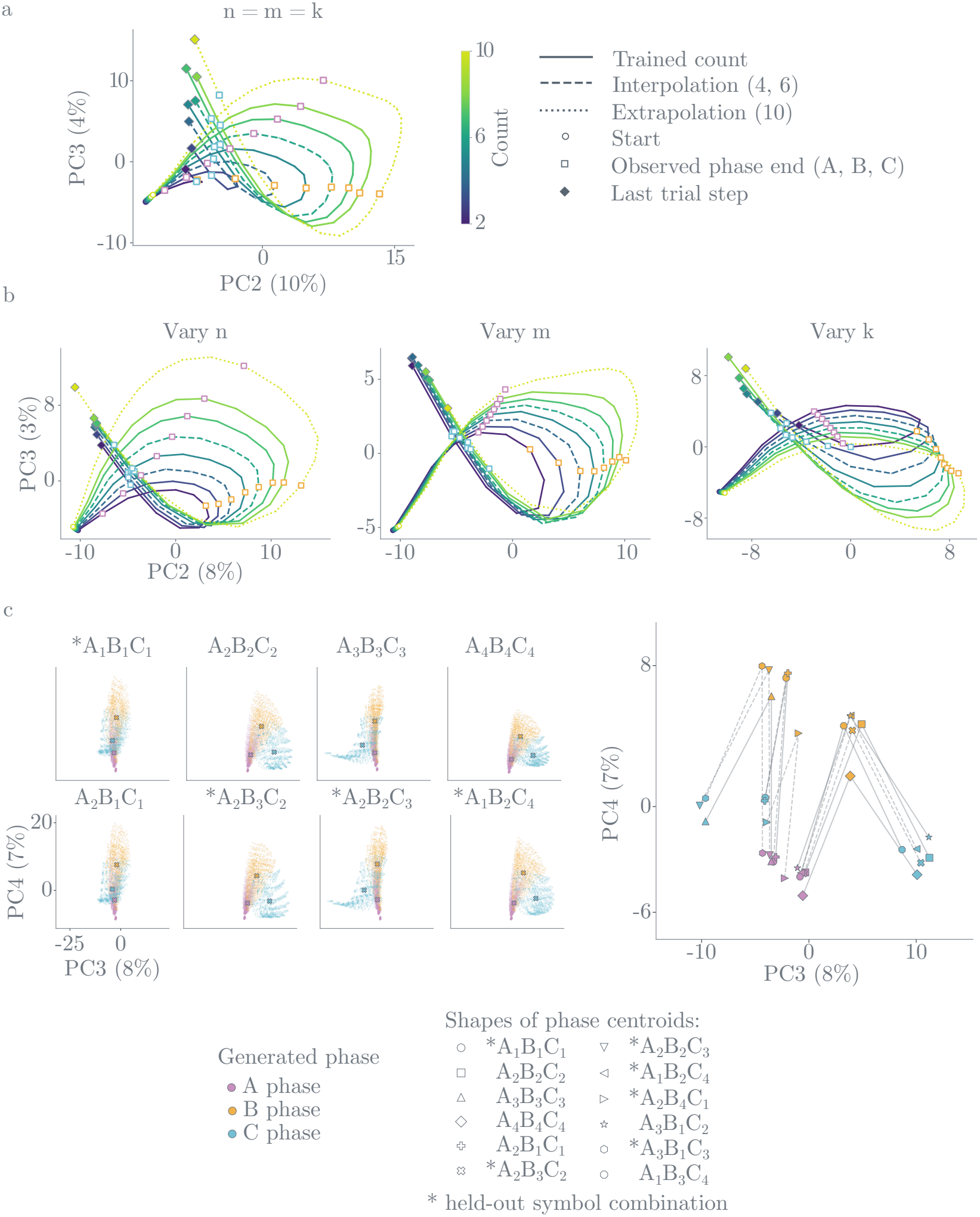
Count-dependent trajectories and role–symbol geometry in remaining principal components. a,b. Same count-sweep analyses as in Fig. 2a,b, but plotting PC2 and PC3 instead of PC1 and PC2. **a**. When *n* = *m* = *k* are varied, held-out interpolation counts remain organised between neighbouring trained-count trajectories in PCA space. **b**. When one count is varied at a time, changing each count primarily affects the corresponding generated phase (legend and colourbar as in panel a). **c**. Same role–symbol analysis as in Fig. 2c, but shown in PC3 and PC4 instead of PC1 and PC2. (Left) Hidden-state trajectories for individual symbol combinations, projected into the shared PCA space. (Right) Phase centroids for the same symbol combinations in the shared PCA space. These remaining components show additional separation between symbol identities, while abstract role progression is less dominant than in the leading component.

**Fig. S3.**
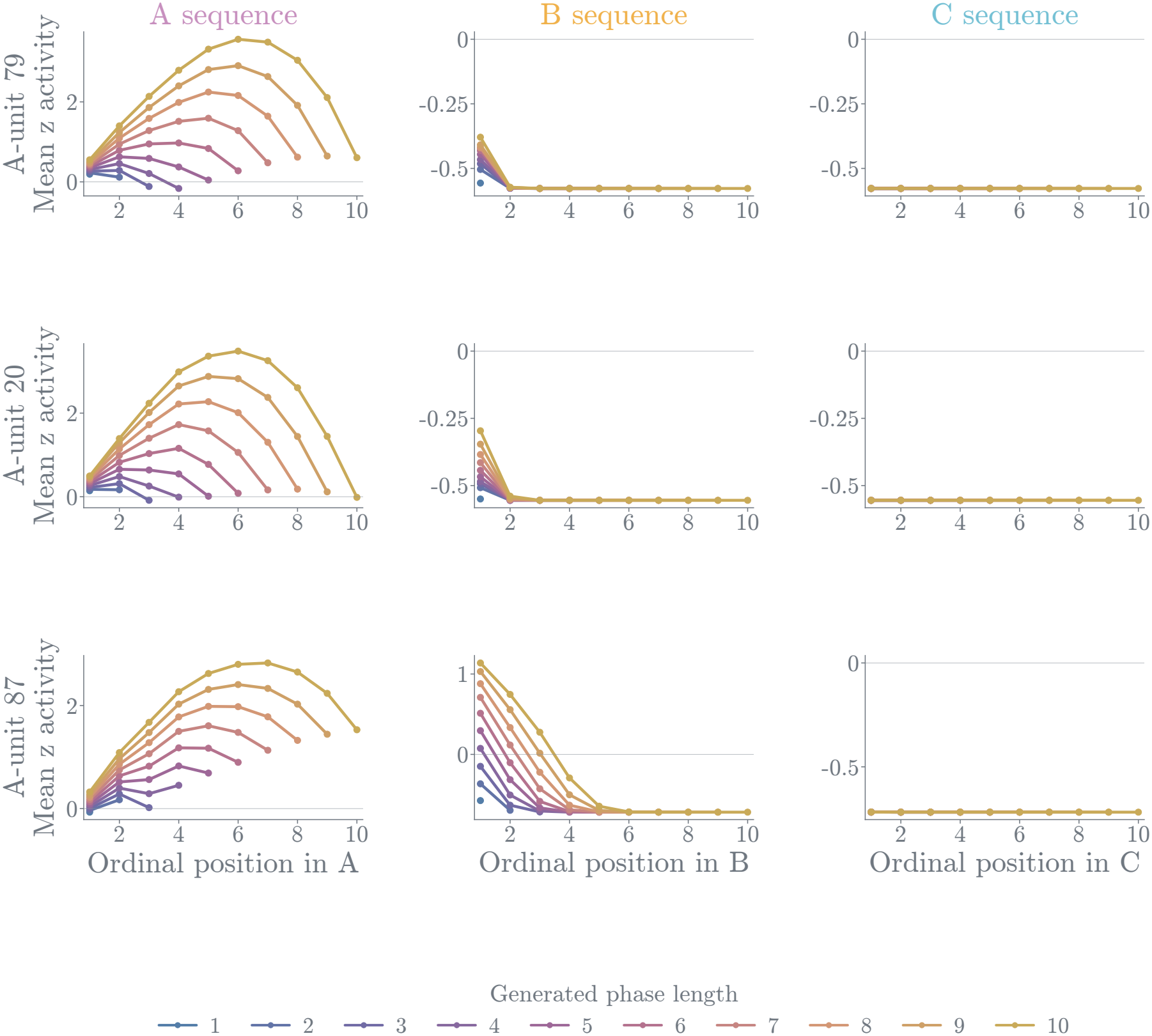
Cross-phase ordinal-position modulation in *A*-preferring neurons. Top *A*-preferring neurons are plotted during the generated *A, B*, and *C* phases. Rows show selected neurons and columns show the analysed generated phase. Curves show mean z-scored activity across eligible correct trials, separately for each generated phase length and ordinal position.

**Fig. S4.**
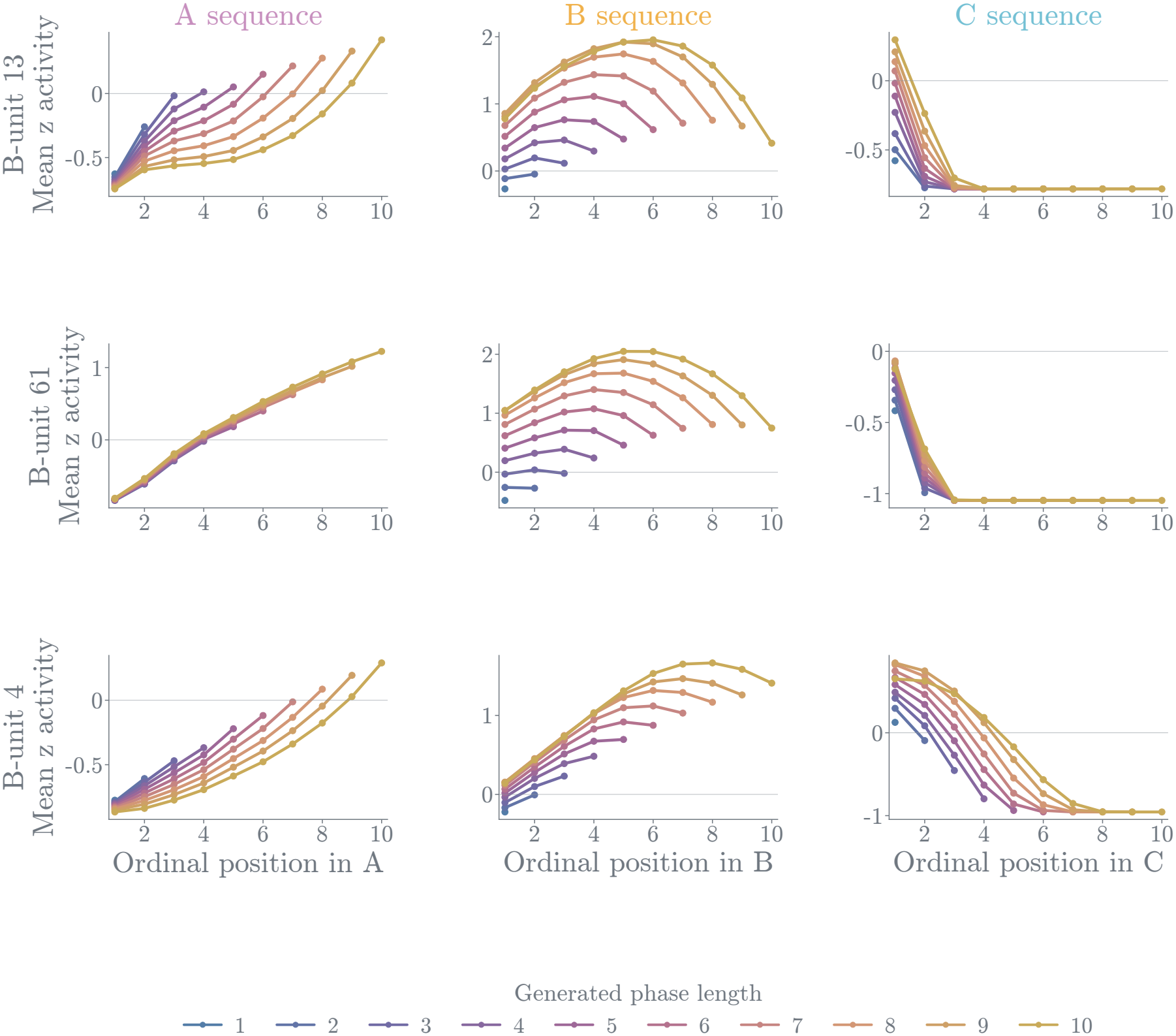
Cross-phase ordinal-position modulation in *B*-preferring neurons. Top *B*-preferring neurons are plotted during the generated *A, B*, and *C* phases. Rows show selected neurons and columns show the analysed generated phase. Curves show mean z-scored activity across eligible correct trials, separately for each generated phase length and ordinal position.

**Fig. S5.**
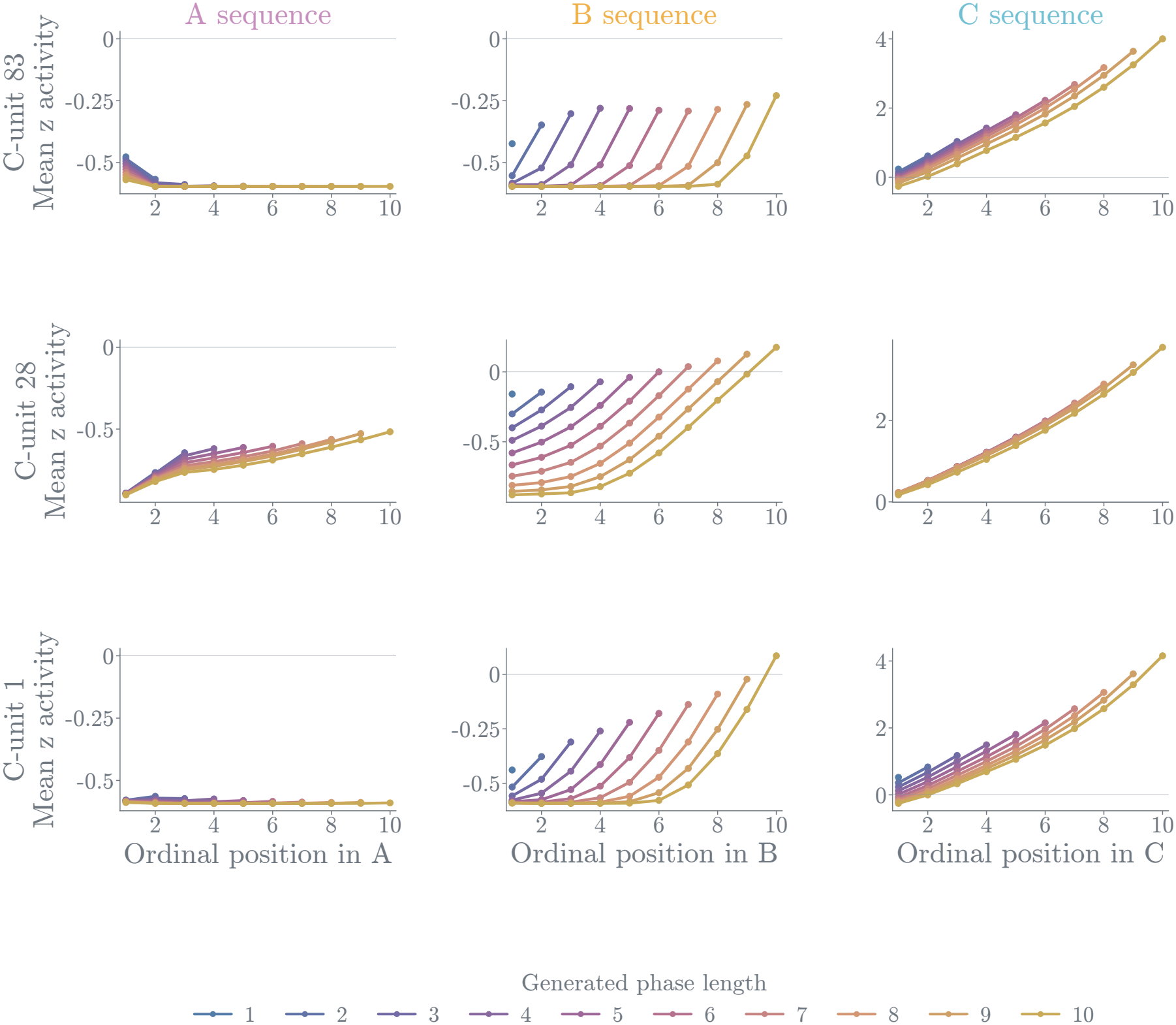
Cross-phase ordinal-position modulation in *C*-preferring neurons. Top *C*-preferring neurons are plotted during the generated *A, B*, and *C* phases. Rows show selected neurons and columns show the analysed generated phase. Curves show mean z-scored activity across eligible correct trials, separately for each generated phase length and ordinal position.

